# Building a magnetic particle-mounted aptazyme-based FB1 electrochemical sensor through cross-methodological discovery of complementary aptamer binder (CAB) elements

**DOI:** 10.64898/2026.11.28.769844

**Authors:** Avinash Vahinde, Bipin Singh, Souradyuti Ghosh

**Affiliations:** Centre for Life Sciences, Mahindra University, Hyderabad, Telangana, India; Interdisciplinary Centre for Nanosensors and Nanomedicine, Mahindra University, Hyderabad, Telangana, India

## Abstract

Fumonisin B1 (FB1), the most abundant and toxicologically significant fumonisin, contaminates maize and cereal-based commodities worldwide and impairs neural, hepatic, and renal function in mammals. Regulatory limits in the low ppm range call for rapid, sensitive detection methods. Conventional chromatographic (HPLC-FLD, LC-MS/MS, TLC) and immunological (ELISA, lateral flow) methods are reliable, but they depend on centralized instrumentation, derivatization, or antibodies. Aptamers offer a low-cost, stable, and readily modifiable alternative. Indirect sensing strategies that use complementary aptamer binders (CABs), which are displaced when the target binds, have enabled diverse optical, electrochemical, and spectroscopic transduction schemes for FB1. However, existing CAB discovery approaches, such as microarrays and Förster resonance energy transfer, require costly platforms or chemically labeled oligonucleotides. Here, we investigate three independent label-free methods for discovering CABs: colorimetry, fluorescence, and electrochemistry, all applied to unlabeled oligonucleotides and the FB1 aptamer. The identified CAB was combined with a hemin G-quadruplex DNAzyme and a magnetic microparticle-immobilized FB1 aptamer to build an FB1-responsive aptazyme sensor. We evaluated the sensor’s limit of detection, dynamic range, and reproducibility in aqueous buffer, milk, and corn extract. Overall, this work introduces label-free CAB discovery methods, a new CAB sequence, and a microparticle-based FB1 responsive aptazyme biosensor capable of functioning in a several food matrices.

## Introduction

Mycotoxins are toxic secondary metabolites produced by filamentous fungi such as species belonging to the genera *Fusarium*, *Aspergillus*, and *Penicillium*, which colonize crops during growth in the field as well as during harvest, transport, and storage. Their biosynthesis is not essential to fungal growth but is instead triggered as a stress response, growth, as well as external factors such as lipid under favorable environmental conditions [1], particularly elevated temperature and humidity, making warm, humid agroecological regions especially prone to contamination [2], [3], [4]. Among the various classes of mycotoxins, the fumonisins constitute one of the most agriculturally and toxicologically significant groups, contaminating maize and a range of other cereal-based commodities worldwide and causing substantial economic losses to the agriculture and livestock sectors [2], [3]. Fumonisins are synthesized mainly by *Fusarium verticillioides* and *Fusarium proliferatum*, the two dominant fungal producers associated with maize contamination, although several other *Fusarium* species and certain strains of *Aspergillus* have also been reported to generate these toxins [3], [5], [6]. Of the fumonisin analogues identified to date, fumonisin B1 (FB1) is produced in the greatest proportion, typically accounting for the majority of total fumonisin content in naturally contaminated maize and rice, and it is consequently regarded as both the most abundant and the most toxicologically important member of the fumonisin family [2], [3]. FB1 is identified as a major toxin that damages neural, liver, and kidney function in mammalian physiology[3], [7], [8], [9], [10]. All major global health agencies have recommended permitted FB1 level in food and animal feeds in the range lower ppm range (e.g., 0.2 – 4 ppm (0.276 – 5.52 µM) for European Union and 2 – 100 ppm (2.76 – 138 µM) for United States Food and Drug Administration) [11], [12]. Rapid detection of FB1 is therefore a major objective towards ensuring global food safety.

A range of conventional analytical methods involving centralized instruments have been developed for the detection and quantification of FB1, which can be broadly classified into chromatographic and immunological approaches. Among the chromatographic techniques, high-performance liquid chromatography coupled with fluorescence detection (HPLC-FLD) remains one of the most widely applied methods, since FB1 lacks a native chromophore and therefore requires pre-column derivatization, commonly with o-phthaldialdehyde or 9-fluorenylmethyl chloroformate (FMOC), to enable sensitive fluorescence-based quantification across diverse food matrices [13], [14]. Liquid chromatography-tandem mass spectrometry (LC-MS/MS) offers greater specificity and sensitivity than HPLC-FLD, as demonstrated by a validated method for FB1 quantification in bovine milk that achieved a limit of quantification of 0.1 μg/kg [15]. Thin-layer chromatography (TLC), by contrast, provides a simpler and more cost-effective alternative, exemplified by a reversed-phase TLC method employing fluorescamine derivatization and densitometric quantification of FB1 in maize [16], though it offers comparatively lower sensitivity and throughput.

Immunological methods represent a second major category, relying on antibody-antigen recognition for rapid screening. Enzyme-linked immunosorbent assay (ELISA) formats, including a chemiluminescence-based competitive ELISA with a detection limit of 0.09 μg/L [17] and an early sensitive ELISA developed for cereals [18], have been extensively used for FB1 monitoring. Lateral flow immunoassays (LFIAs) have further extended this approach to point-of-care testing: fluorescent “turn-on” probes with enhanced antibody activity [19] (Yu et al., 2024) and an IgY-conjugated gold nanoparticle achieving detection consistent with regulatory limits [20] (Tran et al., 2019) illustrate signal-enhancement strategies, while a universal Europium-labeled probe assay [21] and a silver-enhanced gold nanoparticle strip for simultaneous FB1/deoxynivalenol detection [22] demonstrate further gains in sensitivity and multiplexing capability.

Aptamers are short, chemically synthesized single-stranded DNA or RNA oligonucleotides selected in vitro to bind a target molecule with high affinity and specificity through conformational folding into stable secondary or tertiary structures [23]. Compared with conventional immunoassays and antibody-based non-aptamer biosensors, aptamers offer lower production cost, greater chemical stability, ease of modification and reproducible batch-to-batch synthesis, making them well suited to rapid FB1 biosensing. In direct-detection formats, the aptamer itself generates a measurable signal upon FB1 binding, generating electrochemical or optical readout. This methodology has been utilized in FB1 detection through a bipolar-electrode electrochemiluminescence platform using multi-walled carbon nanotubes with the aptamer immobilized on a gold surface [24]. Similarly, a nuclease-protection assay in which aptamer-FB1 binding makes the complex susceptible to DNase I cleavage and modulation of graphene oxide-based fluorescence quenching, where the digestion then recycles the released toxin for further signal amplification [25]. Additionally, photoelectrochemical or Raman spectroscopy-based detection was demonstrated using a self-powered photoelectrochemical sensor pairing a ZnIn2S4/WO3 photoanode with an Au@W-Co3O4 photocathode [26] and a silver-coated porous silicon SERS platform with the FB1 aptamer immobilized on the nanostructured surface [27].

On the other hand, indirect sensing strategy relies on a complementary sequence hybridized to the FB1 aptamer, which dissociates or is displaced upon target binding, thereby altering a measurable signal. In one such approach, a complementary DNA sequence immobilized on gold nanorods dissociates upon FB1-aptamer binding, enabling dual fluorometric and surface-enhanced Raman spectroscopy (SERS) readout [28]. A related strategy immobilizes the aptamer on photonic silica crystals, where FB1 binding releases a fluorescently labeled complementary strand, producing a quantifiable decrease in fluorescence [29]. A newly truncated FB1 aptamer (Apt40) binding a complementary RNA has also been coupled with CRISPR-Cas12a trans-cleavage for dual fluorescent and lateral-flow readout [30]. Aptamer-target binding has further been shown to simultaneously modulate fluorescence and photocurrent signals in a metal-organic framework-based platform [31], while metal-nanoparticle-labeled complementary DNA probes released upon FB1 binding have enabled ICP-MS-based quantification [32] and pH-controlled dye release has enabled colorimetric multiplex detection [33]. Magnetic bead-immobilized, quantum-dot-labeled complementary probes that dissociate upon FB1 binding, enriching the aptamer-toxin complex for electrochemical signal generation, have also been reported [34], alongside a TiO2-porous silicon fluorescence-enhancing platform in which aptamer dissociation upon FB1 binding generates an amplified fluorescent signal [35].

The advantage of CABs in sensor design is clearly obvious by the diversity of sensing and transducing techniques used for FB1 detection in the aforementioned studies. Despite this advantage, there is only one set of CAB that remained associated with FB1 aptamer. In fact, methods for CAB discovery remains significantly underexplored compared to their usage in biosensing. A microarray-based technique validated pre-existing CABs for ATP. However, such method would be expensive. Another possibility would be to use Foster resonance energy transfer (FRET) methods where the donor and quenchers are to be placed on the aptamer and CAB, respectively. However, this would again require HPLC purified chemically labeled oligonucleotides, increasing assay cost. Given the number of reported aptamers against a versatile range of single epitope targets, label-free methods for CAB discovery would benefit development of novel biosensing and transducer strategy.

In this study, we explore three independent methods for CAB discovery, namely, colorimetry, label-free fluorescence, and electrochemistry on the same set of unlabeled CAB oligonucleotides and FB1 aptamer. The discovered CAB was then combined with a hemin G-quadruplex DNAzyme and magnetic microparticle-immobilized anti-FB1-aptamer, generating a FB1-responsive aptazyme sensor. The microparticle-bound aptazyme was then investigated for its FB1-sensing performance in aqueous solution, milk, and corn extract for limit of detection (LOD), detection range, and reproducibility studies. Overall, this study reports new anti-FB1-aptamer related CAB discovery methods, a new CAB sequence, and its translation into a FB1-sensing microparticle-bound aptazyme sensor.

## Materials and Methods

### Preparation of the G-Quadruplex and Hemin (DNAzyme) complex

The G-quadruplex-forming sequence (5 µM) in GQ buffer (12.5 mM Tris, 75 mM NaCl, 10 mM KCl, 0.015% Triton X-100, and 0.5% DMSO) was denatured at 95 °C for 10 minutes in a dry bath block. The sample was allowed to cool passively to 35–40 °C to facilitate G-quadruplex folding. Subsequently, hemin (final concentration: 4 µM; prepared as a stock in DMSO and diluted in GQ buffer) was added to the folded G-quadruplex, and the mixture was incubated at room temperature in the dark for 1 hour to form the G-quadruplex-hemin complex.

### Immobilization of biotinylated capture sequence on magnetic beads and surface blocking

Using a magnetic separator, streptavidin-coated magnetic beads (binding capacity: 150 pmol/mg; 333.3 µL or 3333.3 µg, corresponding to 500 pmol or 2 µM in 250 µL of biotinylated oligonucleotide) were washed three times with TEN_100_ buffer (10 mM Tris-HCl, 1 mM EDTA, and 100 mM NaCl). Subsequently, the beads were resuspended in a solution of biotinylated oligonucleotide (1000 pmol; final concentration: 4 µM) in TEN_100_ buffer (total volume: 250 µL) and incubated at room temperature for 30 minutes. Following immobilization, the beads were washed three times with TEN_1000_ buffer (10 mM Tris-HCl, 1 mM EDTA, and 1 M NaCl) to remove unbound or non-specifically bound oligonucleotides. To minimize non-specific binding, the beads were blocked with 1% (w/v) bovine serum albumin (BSA) and 100 ng/µL (5 µg) genomic DNA in TEN_100_ buffer (total volume: 250 µL) at room temperature for 30 minutes. Afterward, the beads were washed three times with TEN_1000_ buffer and once with TEN_100_ buffer. The functionalized beads were resuspended in TEN_100_ buffer (total volume: 250 µL) and stored at 4 °C for future use.

### Colorimetric assay

An oligonucleotide (10 pmol; 0.33 µM) containing the FB1 aptamer sequence and a region complementary to the biotinylated capture sequence was prepared in FB1 aptamer buffer (100 mM NaCl, 20 mM Tris, 2 mM MgCl₂, 5 mM KCl, and 1 mM CaCl₂; pH 7.6) and snap-cooled. Subsequently, FB1 (100 pmol; 3.3 µM) was added to achieve a total reaction volume of 30 µL, and the mixture was incubated at 37 °C for 30 minutes. Two types of reactions were prepared: one containing FB1 (toxin-positive) and one without FB1 (toxin-negative). The respective G-quadruplex/hemin-forming CAB sequences (10A, 10B, 12A, 12B, 16A, and 16B; 10 pmol, 0.25 µM) were added to the tubes (final volume: 40 µL in FB1 buffer), and the mixtures were incubated at room temperature in the dark for 30 minutes. During this incubation, 5 µL of the magnetic bead–biotinylated oligonucleotide complex stock (10 pmol in TEN100 buffer) was added to fresh tubes, and the beads were washed three times with FB1 buffer using a magnetic separator for buffer exchange. Next, 40 µL of the aptamer/CAB mixture was added to the respective bead-containing tubes and incubated at room temperature for 30 minutes. For buffer exchange, the beads were washed once with FB1 buffer and twice with citrate-phosphate buffer (CPB; 39.6 mM Na₂HPO₄·12H₂O and 119.7 mM C₆H₈O₇, pH 4.5). For colorimetric detection, 70 µL of substrate solution containing ABTS (6 mM) and H₂O₂ (60 mM) in CPB was added to each tube and incubated at room temperature in the dark for 1 hour. Absorbance was measured at 405 nm using a microplate reader.

### Fluorescence assay

The oligonucleotide comprising the FB1 aptamer sequence and a complementary biotinylated capture sequence (10 pmol; 0.2 µM) was prepared in FB1 aptamer buffer (100 mM NaCl, 20 mM Tris, 2 mM MgCl₂, 5 mM KCl, and 1 mM CaCl₂; pH 7.6) and snap-cooled. Subsequently, FB1 (100 pmol; 2 µM) was added to achieve a total reaction volume of 50 µL, and the mixture was incubated at 37 °C for 30 minutes. Two types of reactions were prepared: one containing FB1 (toxin-positive) and one without FB1 (toxin-negative). The respective G-quadruplex-forming CAB sequences (10A, 10B, 12A, 12B, 16A, and 16B; 10 pmol, 0.16 µM) were added to the tubes along with FB1 buffer to bring the final volume to 60 µL, and the mixtures were incubated at room temperature in the dark for 30 minutes. Next, SYBR Green-I (final concentration: 1×) was added directly to each reaction, the final volume was adjusted to 70 µL using FB1 buffer, and the mixtures were incubated at room temperature in the dark for 30 minutes. Fluorescence was recorded at an excitation wavelength of 497 nm and an emission range of 400–650 nm.

### Electrochemistry assay

The oligonucleotide containing the FB1 aptamer sequence and regions complementary to the biotinylated capture sequence (10 pmol; 0.2 µM) was prepared in FB1 aptamer buffer (100 mM NaCl, 20 mM Tris, 2 mM MgCl₂, 5 mM KCl, and 1 mM CaCl₂; pH 7.6) and snap-cooled. Subsequently, FB1 (100 pmol; 2 µM) was added to achieve a total reaction volume of 50 µL, and the mixture was incubated at 37 °C for 30 minutes. Two sets of reactions were prepared: one containing FB1 (toxin-positive) and one lacking FB1 (toxin-negative). The respective G-quadruplex-forming CAB sequences (10A, 10B, 12A, 12B, 16A, and 16B; 10 pmol, 0.16 µM) were added to the tubes, bringing the final volume in FB1 buffer to 60 µL, and the mixtures were incubated at room temperature for 30 minutes. Next, Methylene blue (final concentration: 35 µM) was added directly to each reaction, the final volume was adjusted to 70 µL using FB1 buffer, and the mixtures were incubated at room temperature for 30 minutes. A 60 µL of each sample was applied to a screen-printed carbon electrode (SPCE), and square wave voltammetry (SWV) was performed using a Metrohm with the following parameters: E_begin_ = -0.8 V, E_end_ = 0.2 V, E_step_ = 0.005 V, E_amp_ = 0.02 V, and frequency = 10 Hz.

### Determination of the Limit of Detection (LOD)

The FB1 aptamer, comprising the FB1 aptamer sequence and a complementary biotinylated capture sequence (10 pmol; 0.33 µM), was prepared in FB1 aptamer buffer (100 mM NaCl, 20 mM Tris, 2 mM MgCl₂, 5 mM KCl, and 1 mM CaCl₂; pH 7.6) and snap-cooled. To determine the limit of detection (LOD), FB1 was spiked into three different matrices (water, milk, and corn extract) at ten concentrations (3.3 µM, 0.666 µM, 0.133 µM, 0.026 µM, 5 nM, 1 nM, 200 pM, 40 pM, 8 pM, and 1.6 pM) in a reaction volume of 30 µL. A toxin-free sample served as the negative control, resulting in a total of 11 reactions per matrix (ten FB1 concentrations and one blank sample). The mixtures were incubated at 37 °C for 30 minutes. Subsequently, the CAB16A sequence (15 pmol; 0.375 µM) in FB1 buffer was added to each tube to bring the total volume to 40 µL, and the mixtures were incubated at room temperature in the dark for 30 minutes. During this incubation, 7.5 µL of the magnetic bead–biotinylated oligonucleotide complex stock (15 pmol in TEN100 buffer) was added to fresh tubes, and the beads were washed three times with FB1 buffer using a magnetic separator for buffer exchange. Then, the 40 µL aptamer/CAB mixture was added to the respective bead-containing tubes and incubated at room temperature for 30 minutes. For buffer exchange, the beads were washed once with FB1 buffer and twice with CPB (39.6 mM Na₂HPO₄·12H₂O and 119.7 mM C₆H₈O₇, pH 4.5). The beads were resuspended in 70 µL of CPB containing 0.3 mM TMB and 3.7 mM H₂O₂, and the mixture was incubated at room temperature for 60 minutes. Immediately before measurement, H₂SO₄ (final concentration: 300 mM) was added to stop the reaction. A 60 µL of each sample was placed onto a screen-printed carbon electrode (SPCE), and square wave voltammetry (SWV) was performed using a Metrohm with the following parameters: E_begin_ = -0.8 V, E_end_ = 0.2 V, E_step_ = 0.005 V, E_amp_ = 0.02 V, and frequency = 10 Hz.

## Results and Discussion

### CAB design and sequence

A structure-guided approach would arguably be the best way to identify regions that are essential in aptamer-binding, and accordingly CAB design. Since FB1-aptamer complex structure remains unreported till date, molecular simulation studies on HADDOCK and Boltz servers were conducted by docking the FB1 toxin SMILES with the aptamer sequence to identify potential binding regions (Fig 1). The objective was to determine whether the toxin interacts with a distinct region of the aptamer. The simulation analysis from the topmost models revealed that the toxin consistently interacts with a specific internal region of the aptamer, namely, 19^th^ to 23^rd^ nucleotides and 33^rd^ to 40^th^ nucleotides (Fig 1A and B). Other regions function primarily as supportive or peripheral sequences that stabilize the overall binding conformation. Subsequently, further experiments were conducted to validate these observations.

**Figure 1.**
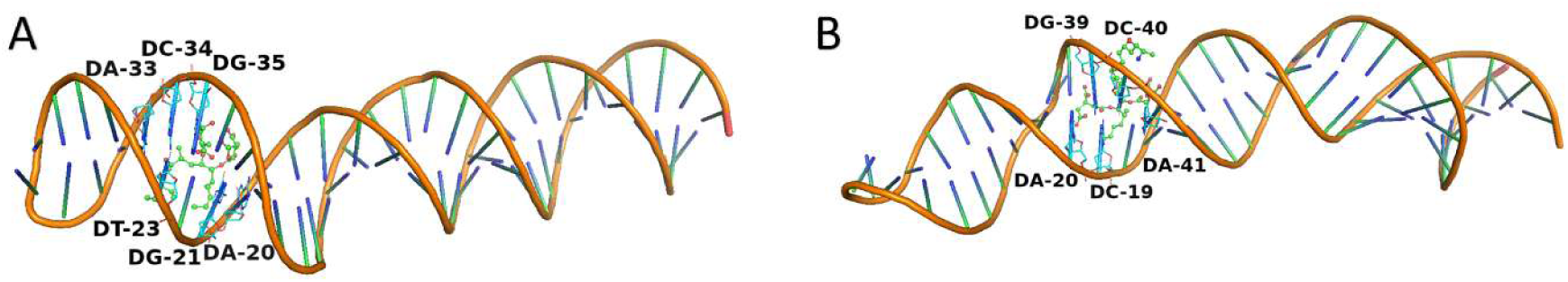
Molecular docking of FB1 molecule on the FB1 aptamer using Haddock (Panel A) and Boltz (Panel B).

While designing, we avoided using CAB’s with less than 10 nt because of their inherently poor thermodynamic stability and subsequently insufficient hybridization specificity. Poor thermodynamic stability may also make short duplex bindings more vulnerable to dissociation even under toxin free experimental conditions due to ambient temperature thermal energy, eventually compromising hybridization specificity (Rychlik, W., Spencer, W.J., & Rhoads, R.E. (1990)) (Pienaar, E., Theron, M., Nelson, M., & Viljoen, H.J. (2005)). Similarly, we did not choose the CAB’s with more than 16-mer as the resulting duplex would gain significant thermodynamic stability and may not get replaced by the toxin.

Accordingly, we selected six potential CAB binding sites across the aptamer structure that were designed and designated as 10A, 10B, 12A, 12B, 16A, and 16B for further investigation and validation (Figure 2A – F). The numericals within the CAB nomenclature are indicative of the length of the CAB. Among these CABs evaluated, the respective aptamer binding regions of 10A, 12B, and 16A coincided with that from the simulation. Given our focus on novel CAB discovery, we deliberately omitted previously reported CAB-associated repetitive nucleotide regions (15^th^ to 32^nd^ nucleotide as well as 43^rd^ to 60^th^ nucleotides, having identical 17 nt sequences).

**Figure 2.**
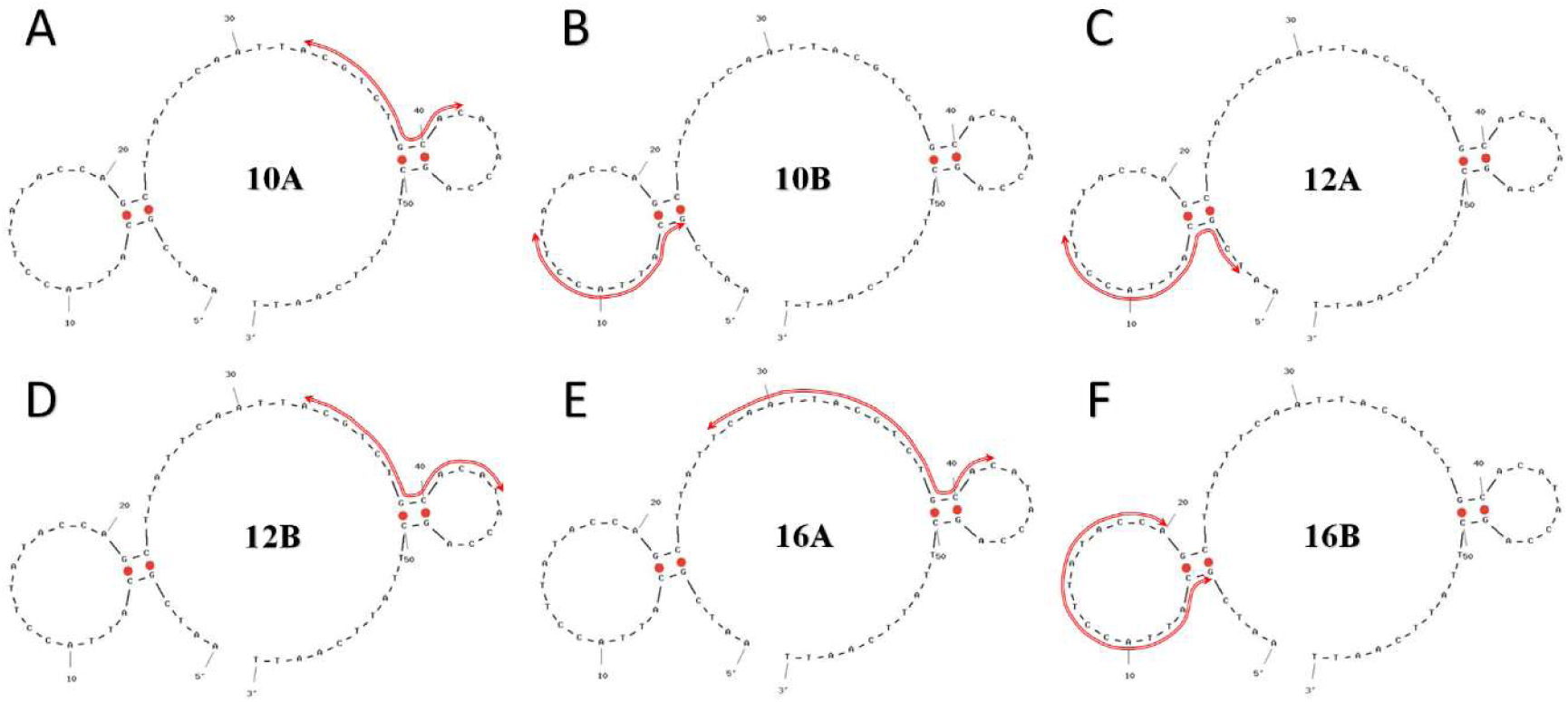
Regions of CAB binding against the FB1 aptamer.

Next, we further evaluated the proposed CABs to identify their sensitivity towards FB1 toxin binding using three distinct experimental methods (Fig 3). Generally, in all three assays, the aptamer is incubated with either the toxin or water (negative control); this induces a conformational change (induced folding) in the aptamer, thereby blocking one or more potential CAB hybridization site. Subsequently, a CAB-reporter conjugate oligonucleotide is added, followed by a reporter-specific bioanalytical assay (colorimetry, fluorescence, or electrochemistry). We anticipated that a assay response from a site mutual to both CAB and aptamer would be different between toxin presence/absence samples. The next section describes our bioanalytical assay outcomes from colorimetry, fluorescence, and electrochemistry. Since the CAB binds only to toxin-free regions of the aptamer, the signal was anticipated to be responsive to the toxin presence. In the colorimetric assay (Fig 5A), For the fluorescence assay (Fig 4B), following incubation with CAB and subsequently with SYBR green (step 2 and 3), absence of toxin would promote CAB-aptamer duplex hybridization in the absence of toxin, causing increase in fluorescence. For electrochemical assay (Figure 4C), the CAB/aptamer mixture post-FB1 exposure would be incubated with methylene blue (MB) followed by square-wave voltammetry (SWV) (step 3-5). The inverse correlation between aptamer-CAB hybridization and free MB in solution should associate the toxin presence (and subsequent lesser aptamer-CAB hybridization) with higher current. These experiments would be conducted with necessary controls, such as aptamer-free and CAB-free blank samples.

**Figure 3.**
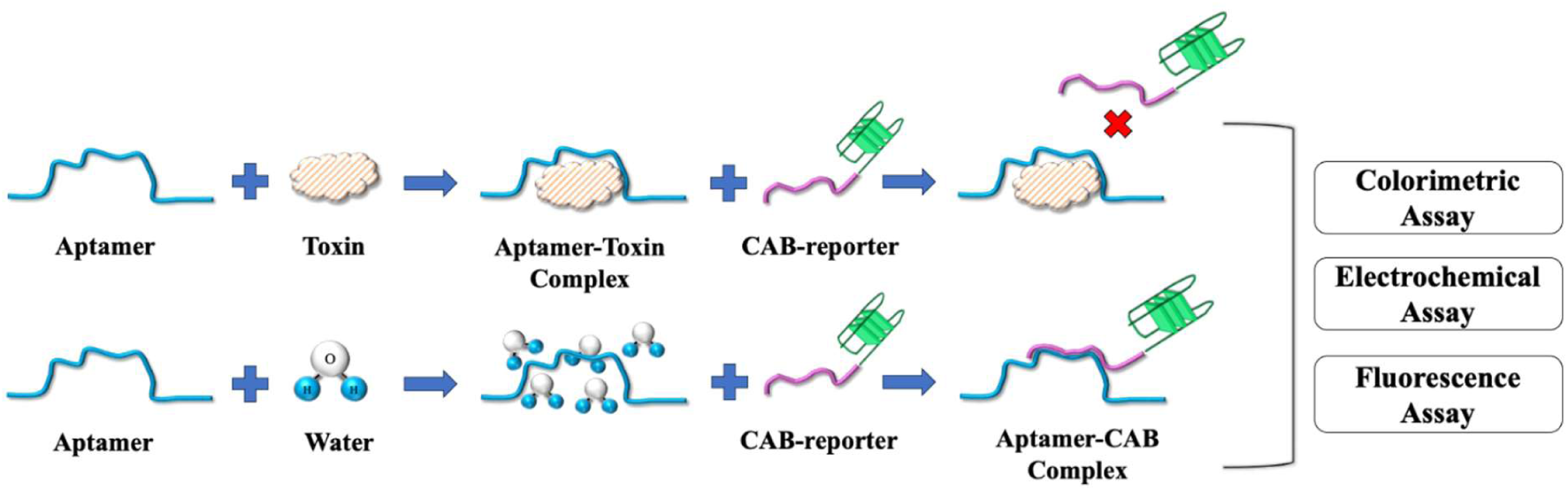
General workflow for CAB binding to free aptamer or aptamer-toxin complex followed by various analytical assays.

**Figure 4.**
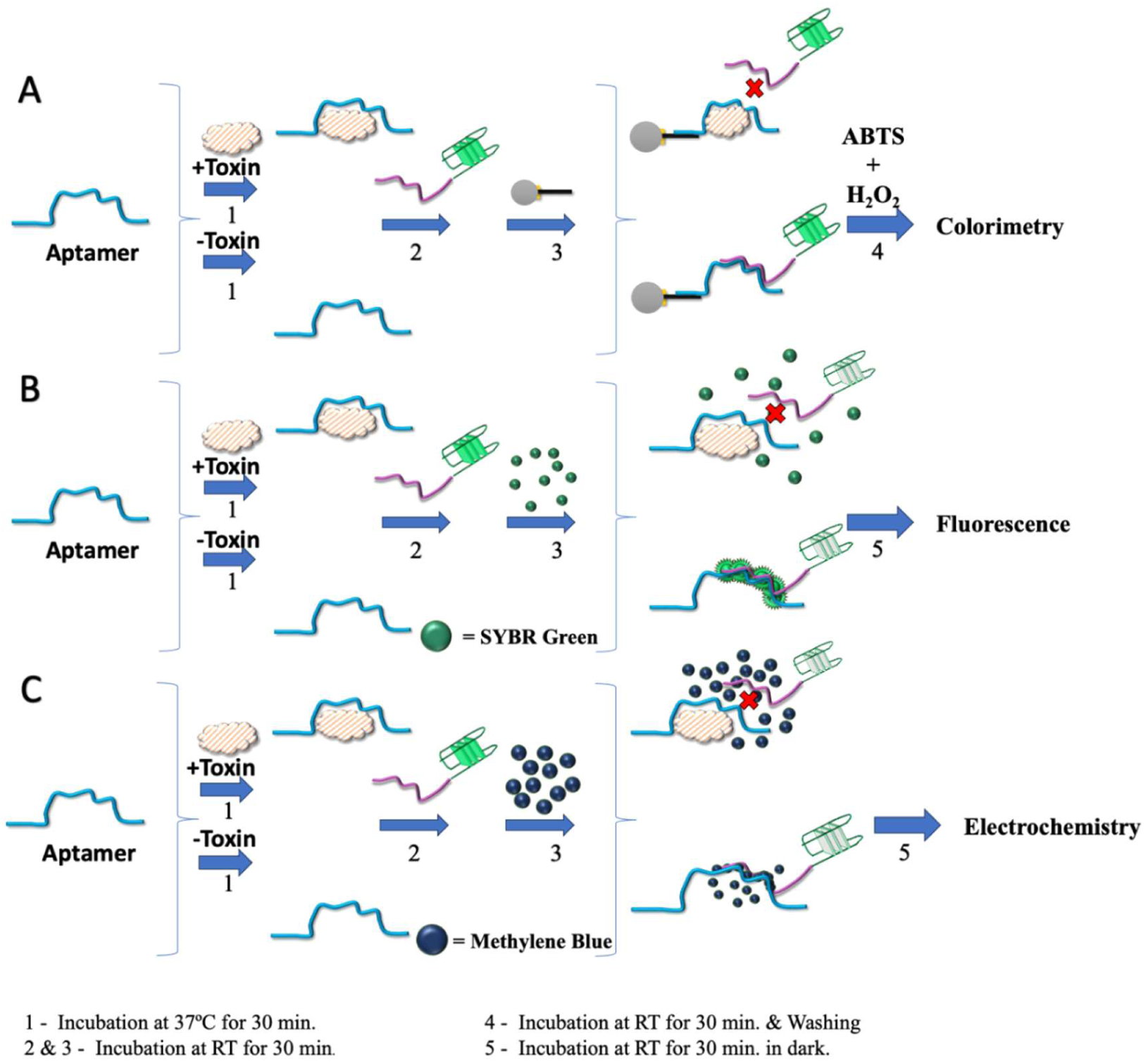
Workflow for CAB binding against aptamer-toxin complex or toxin-free aptamer followed by colorimetry (Panel A), fluorescence (Panel B), or electrochemistry (Panel C).

**Figure 5.**
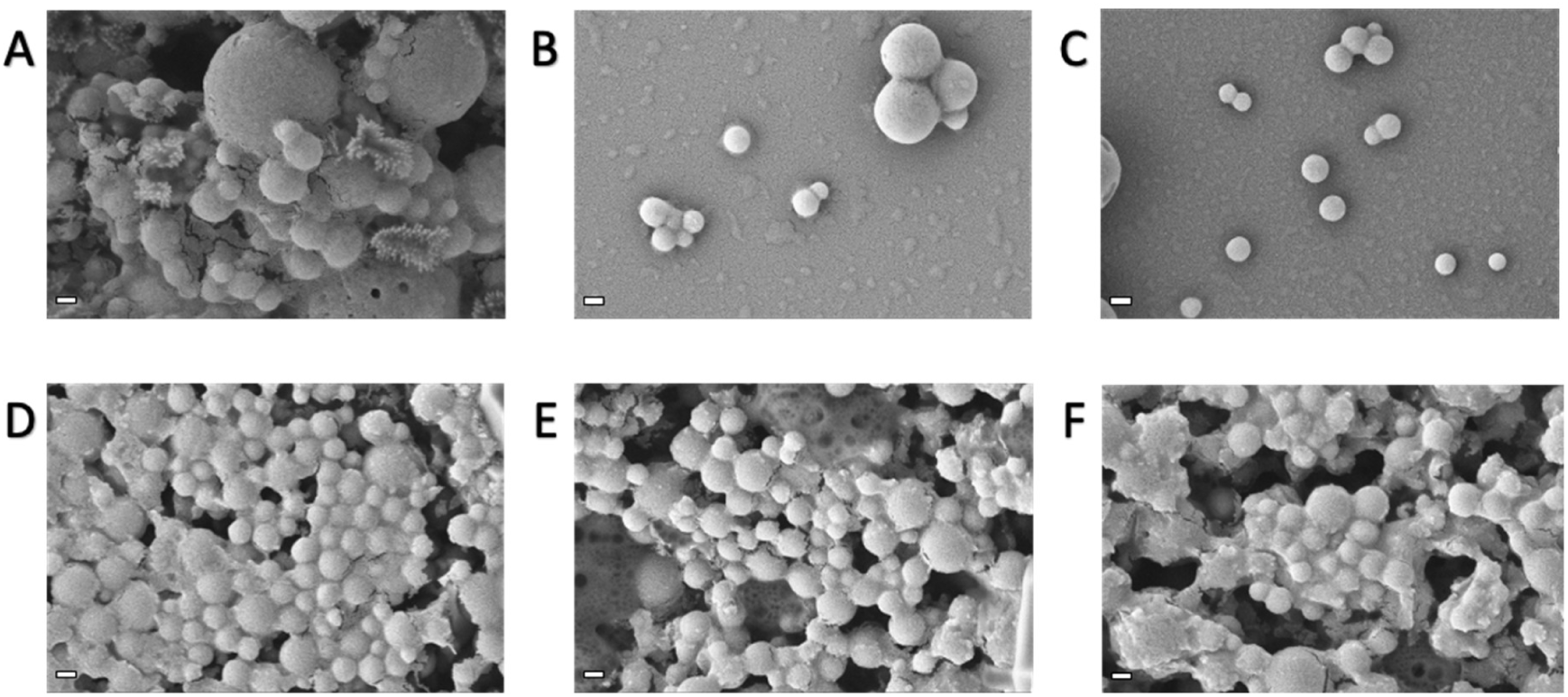
Step-by-step FE-SEM characterization of the sensor assembly. Field-emission scanning electron microscopy was used to monitor the sequential construction of the aptamer-based sensing platform on streptavidin-coated magnetic beads. Panel A shows the initial streptavidin-coated magnetic beads. Panel B shows the beads after binding to DENV. Panel C shows the bead-DENV complex after blocking with BSA and genomic DNA. Panel D shows the blocked bead-DENV complex after aptamer attachment. Panel E shows the complex obtained after toxin incubation. Panel F shows the final assembly after the addition of CAB. All images were captured at a 200 nm scale.

### Colorimetric immobilized aptazyme-CAB-mapping assay to identify toxin-occupied regions

As explained earlier, we performed a competitive CAB-mapping assay on a magnetic bead-immobilized aptamer to identify the toxin-binding region on the aptamer using the six proposed CABs (Figure 4A). For each CAB, paired reactions (with and without toxin) were simultaneously carried out. The CAB sequences have been flanked by a horseradish peroxidase mimic hemin DNAzyme reporter for ABTS-based response. Following toxin or water exposure to the aptamer (step 1), CAB-reporter conjugates will be incubated (step 2), followed by immobilization on magnetic beads via a intermediary biotinylated sequence (step 3). After washing-enabled removal of excess or unbound CAB-DNAzyme conjugates, ABTS-H2O2 colorimetry (step 4) would help distinguish the aptamer-CAB-DNAzyme or the aptazyme ensembles from CAB-free ones. Since toxin-free samples would result into successful aptazyme formation, it would result in relatively higher absorbance. Also, that CABs binding to aptamer regions not involved in toxin binding would exhibit comparable hybridization in both toxin present/absent conditions, resulting in similar degree of color generation.

While performing this experiment, scanning electron microscopy (SEM) was performed to monitor the structural morphology change during aptamer immobilization on magnetic particle, toxin binding, and CAB binding. The nanometer-sized magnetic particles, initially in a more disaggregated state, become more aggregated as a result of toxin or CAB binding, presumably due to presence of salt presence in the aptamer buffer (Figure 5A – F). Among the six CABs investigated, the CAB16A exhibited the most distinct absorbance attenuation (∼1.5 fold) in the presence of the toxin, indicating strong inhibition of CAB16A binding to aptamer in presence of FB1 (Fig 6A). This implied that the ‘16A’ binding sequence of the aptamer, a so far unidentified region for ligand binding, is likely involved in toxin recognition and plausibly becomes structurally inaccessible upon toxin binding.

**Figure 6.**
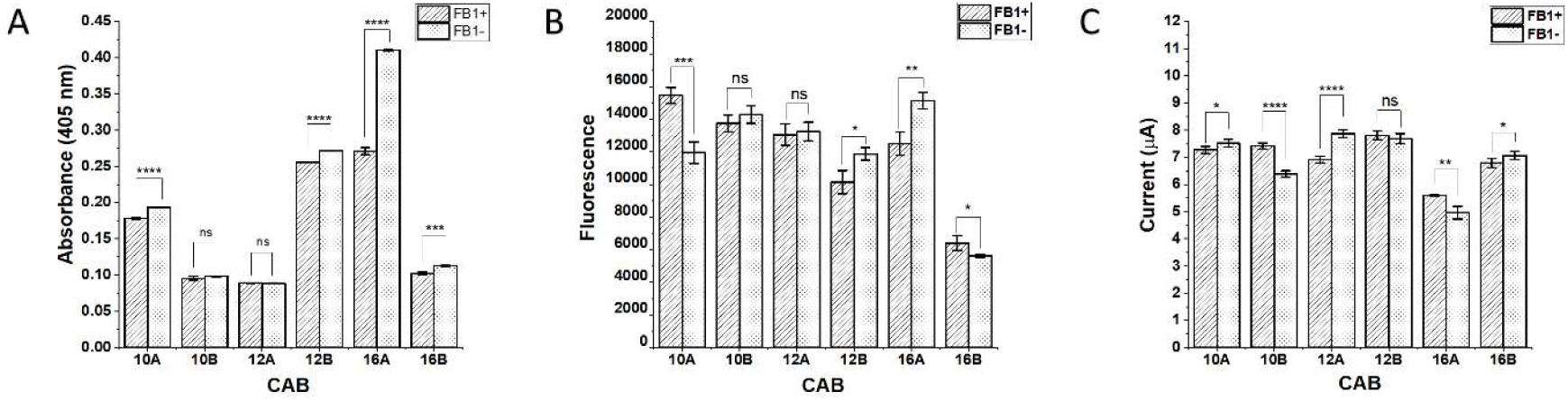
Differential assessment of various CAB candidates for binding to aptamer-toxin complex or toxin-free aptamer using colorimetry (Panel A), fluorescence (Panel B), and electrochemistry (Panel C). Error bar represent standard deviation (n = 3). Statistical analysis was performed using Student’s t-test. P < 0.05 (*), P < 0.01 (**), P < 0.001 (***), P < 0.0001 (****).

### Fluorescence-enabled probing of CAB binding to identify toxin-occupied regions

Next, a fluorescence-based CAB-mapping assay was conducted using the same CAB panel (10A, 10B, 12A, 12B, 16A, and 16B) to assess toxin-induced changes in aptamer accessibility. Unlike the colorimetric method that involved magnetic bead-based immobilization, this assay was performed completely in solution, eliminating the need for magnetic bead capture or washing steps (Figure 4B). In this case, the polyG region connected to the CAB was only transformed to a G-quadruplex and not an active hemin DNAzyme. The aptamer was incubated with either the toxin or water (step 1), followed by CAB hybridization to the exposed or accessible regions of the aptamer (step 2), succeeded by SYBR Green addition (step 3), and fluorescence measurement (step 4). In toxin-free samples, CAB hybridization would cause duplex formation, leading to increased fluorescence due to SYBR Green binding to the aptamer-CAB double stranded structures. Conversely, toxin binding would hinder CAB access to the aptamer, resulting in a reduction of the fluorescence signal.

Among the CABs tested, 16A once again showed the greatest difference in fluorescence for toxin presence/absence (Figure 6B). In accordance with predicted experimental principle, it demonstrated the strongest signal in the absence of the toxin and a relatively low signal (∼1.3 fold) in its presence. This arrangement indicates that addition of the toxin inhibits hybridization of CAB to the 16A region, an observation consistent with the colorimetric experimental data (above), implying that 16A binding region is a critical novel and major toxin-sensitive site of the aptamer.

### Electrochemistry-enabled investigation of CAB binding to identify toxin-occupied regions

Next, a solution-phase electrochemical assay was conducted to evaluate toxin-dependent changes in aptamer accessibility using the same CAB panel. Similar to fluorescence method, this assay was performed without magnetic bead capture or washing steps. Initially, the aptamer was incubated with the toxin or water (step 1), followed by the addition of the CAB to allow for hybridization with the accessible regions of the aptamer (step 2). Similar to fluorescence method, the polyG region flanking the CAB was allowed to adopt a G-quadruplex conformation but not an active hemin DNAzyme form. Methylene blue (MB) was then added as a redox-active duplex DNA-specific binder (step 3). Toxin binding would prevent CAB-mediated duplex formation, leading to relatively greater amount of MB presence in solution, facilitating electron transfer to the electrode during voltametric measurement. In contrast, toxin-free conditions would lead to lesser freely diffusing MB presence in solution due to association of methylene blue with the DNA structure through intercalation and electrostatic interactions, leading to smaller current magnitudes. Consequently, the electrochemical readout serves as an indirect measure of toxin-dependent CAB binding and the conformational accessibility of the aptamer.

Among the tested CABs, 16A once again exhibited the most differential electrochemical response between toxin presence and absence during square wave voltammetry (∼1.25 fold), In accordance with experimental principle, the toxin presence reflected greater current, indicating higher amount of freely diffusing MB. This outcome aligns with colorimetric and fluorescence assays, confirming that the 16A region is a novel, critical, toxin-sensitive site on the aptamer. novel and major toxin-sensitive site.

After discovering 16A as a highly sensitive CAB for FB1 aptamer through molecular docking, colorimetry, electrochemistry, and fluorescence, next we aimed at detecting FB1 using an aptazyme comprised of the magnetic microparticle mounted aptamer and DNAzyme-conjugated 16A CAB element. The magnetic microparticle would help enrichment, thus enabling us to remove unwanted biomolecules, metabolites, and inhibitors that could interfere with the assay. We attempted to utilize the TMB oxidation response of the hemin DNAzyme as the reporter for an electrochemical biosensing of FB1. First, we wanted to probe the nature of electrochemical oxidation, diffusion of redox mediator, and possible reversible/irreversible current response of TMB using cyclic voltammetry (CV) (Figure S1). The cyclic voltammograms of magnetic microparticles with TMB alone was contrasted with the magnetic microparticle mounted aptazyme (aptamer annealed to 16A conjugated to DNAzyme) in the absence of FB1 toxin (Fig S1A and B). Both voltammograms demonstrated highly reversible redox chemistry with Eox and Ered clearly designated.

Having probed the nature of TMB oxidation in the presence/absence of aptazyme, we next investigated the limit of electrochemical detection of FB1 detection using the microparticle mounted aptazyme setup with 16A CAB as the FB1 responsible CAB element. The working principle would remain the same as Fig 4A, except TMB replacing ABTS. In the highest concentration of FB1, the DNAzyme-16A CAB would remain present in minimal possible concentration, thus generating highest current response during TMB oxidation. With decreasing FB1 concentration, DNAzyme-16A CAB would increasingly be able to bind to aptamer, thus activating the aptazyme. As the aptazyme would oxidize TMB, the current response would decrease, generating an inverse correlation between FB1 concentration and current.

### Limit of detection (LOD) for FB1 detection from aqueous and food samples

Indeed, during the experiment, a concentration-dependent decrease in the electrochemical signal was observed as the toxin concentration declined (Fig 7A). This confirmed that the assay, utilizing the 16A CAB-mediated aptamer detection method, is capable of distinguishing between varying levels of the toxin. The current response decreased alongside the toxin concentration, stabilizing at 200 pM where it was no longer distinguishable from next lower FB1 concentration (i.e., 0 pM in this case) (Fig 7B and C). A limit of detection at 200 pM is well below the lowest EU and US FDA designated safety levels (0.27 and 2.76 µM, respectively). Linear fitting of the calibration curve demonstrates a robust six orders of linear dynamic range (200 pM to 3.33 µM with Pearson ‘r’ value of −0.93) and sensitivity (slope −1.43 ± 0.27 µA/log_10_(Toxin in M)), indicating strong correlation between toxin concentration and signal intensity. Overall, these results indicate that the assay is capable of detecting FB1 from aqueous solution with high sensitivity (LOD 200 pM) and six orders of dynamic range.

**Figure 7.**
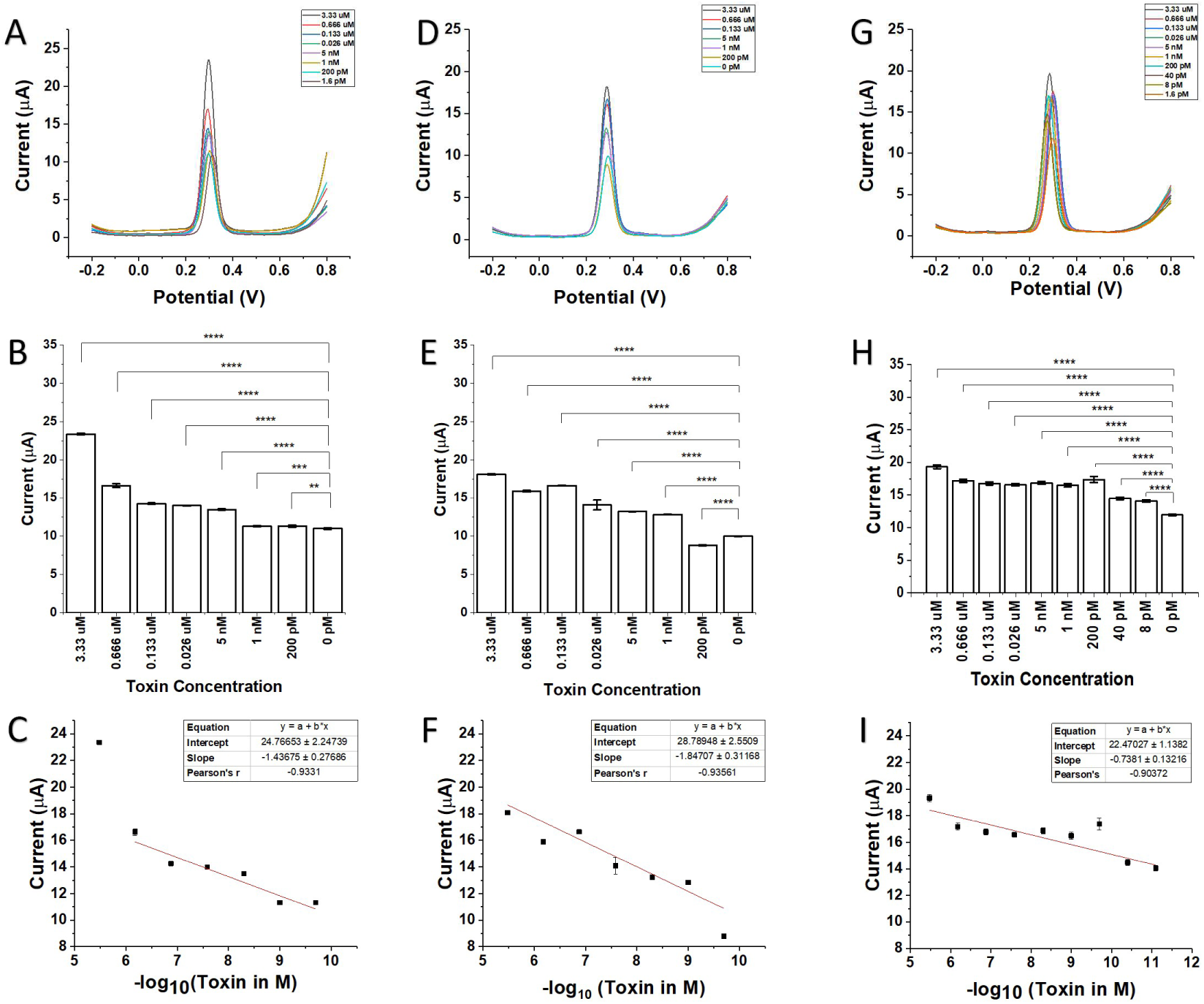
Electrochemical detection of FB1 from aqueous, milk, and corn extract samples. A, Representative SWV data for various concentrations of FB1 in aqueous samples. B, LOD experiment performed for FB1 in aqueous samples. C, Linear fitting for LOD experiment performed for FB1 in aqueous samples. D, Representative SWV data for various concentrations of FB1 in spiked milk samples. E, LOD experiment performed for FB1 in spiked milk samples. F, Linear fitting for LOD experiment performed for FB1 in spiked milk samples. G, Representative SWV data for various concentrations of FB1 in spiked corn extract samples. H, LOD experiment performed for FB1 in spiked corn extract samples. I, Linear fitting for LOD experiment performed for FB1 in spiked corn extract samples. Error bar represent standard deviation (n = 3). Statistical analysis was performed using Student’s t-test. P < 0.05 (*), P < 0.01 (**), P < 0.001 (***), P < 0.0001 (****).

FB1 toxin is commonly found in milk as well, often causing toxicity to those unsuspectingly consuming it. Since FB1 detection in milk would help avert such scenarios by ensuring food safety, we attempted to detect its presence in spiked milk sample. Accordingly, undiluted milk samples were spiked with FB1 and subjected to same assay schematics as in Fig 4A (except replacing ABTS by TMB). Similar to aqueous FB1 detection from aqueous sample, a decrease in electrical current was observed alongside the reduction in toxin concentration that plateaued at 1 nM (Fig 7D, E). This demonstrated that the microparticle-CAB-aptazyme-based detection method remained effective even in a protein-rich and structurally complex medium. Despite the complex nature of the sample matrix, the calibration curve maintained three orders of linear dynamic range (1 nM to 3.33 µM, r = −0.93561) and sensitivity (slope -1.84 ± 0.31 µA/log_10_(Toxin in M)). The effectiveness of integrating a magnetic microparticle-based enrichment into the methodology was especially evident from the fact the assay retained its sensitivity even in a protein-rich and structurally complex medium. Overall, this experiment established that the developed method is capable of detecting FB1 from milk solution with three orders of dynamic range and a LOD (1 nM) that is within the permitted FB1 safety limit.

FB1 contamination is also major source of food poisoning in cereals such as corn occurring due to Fusarium fungi presence during inappropriate storage conditions. Rapid detection of FB1 in corn would help address major public health safety concerns. To investigate whether our aptazyme assay could detect FB1 in corn extract, we spiked FB1 in corn extracted samples followed by electrochemical detection (Figure 4G – I, with ABTS replaced by TMB). Similar to detection in aqueous and milk samples, A quantitative decrease in electric current was observed in correlation with the reduction of toxin concentration in the corn extract; this confirms that the testing method retains its detection capability even in the presence of complex food matrices. The calibration curve once again demonstrated a LOD of 8 pM and linear dynamic range (r = −0.90372, slope −0.73 ± 0.13 µA/log_10_(Toxin in M)) over six orders of magnitude (8 pM to 3.33 µM). A LOD of 8 pM would be well within the permitted safety limits of EU and US FDA. The attenuation in slope (and thus sensitivity) could plausibly be due to corn extract matrix interfering with electrochemical signal generation.

Overall, these results demonstrate that the 16A CAB-based electrochemical platform enables reliable quantitative detection in both aqueous and food-based matrices. In all three media, the current magnitude decreases as the toxin concentration drops. The observed variations in the LOD across aqueous, milk, and corn extract are likely attributable to factors such as analyte accessibility, background matrix components, and the medium’s influence on interfacial electron-transfer processes. Collectively, the obtained data substantiate the reliability and practical utility of this sensing platform for the analysis of complex samples.

### Reproducibility Assay

**Figure 8.**
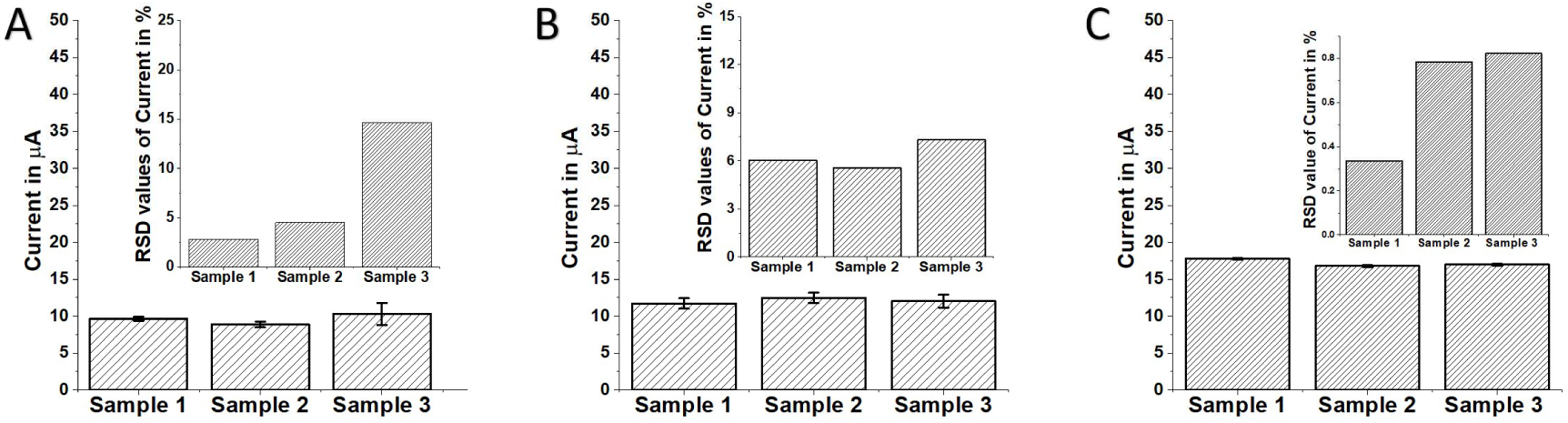
Reproducibility of FB1 detection in aqueous, milk, and corn extract samples. A, Current (µA) and RSD values for three replicates of FB1 measured from aqueous extract samples. B, Current (µA) and RSD values for three replicates of FB1 measured from spiked milk samples. Current (µA) and RSD values for three replicates of FB1 measured from spiked corn extract samples.

To ensure the reproducibility of the assay, the electrochemical response was evaluated across three different matrices i.e., water, milk, and corn extract, using a fixed toxin concentration of 0.026 μM. The current response was recorded for each matrix, and the ‘relative standard deviation’ (RSD) was calculated to verify measurement precision. The mean current values for the replicates varied within 5% for all three matrices, while the corresponding RSD values were mostly below 10%, underscoring the assay’s reproducibility and robustness when applied to complex food samples.

### Conclusions

Fusarium-mediated food contamination is a major challenge towards global food safety in both developing and developed countries. Under conditions of both growth in field, harvest, transport, and storage, Fusarium colonizes cereal crops and produces toxin FB1 which causes hepatotoxicity and nephrotoxicity. Despite the high prevalence of Fusarium fungi contamination in cereals, FB1 detection is traditionally done through LC-MS or HPLC-FLD-based approaches, that are costly, solvent-extensive, and centralized instrument dependent, thus mostly inaccessible for resource-constrained regions. An alternative FB1-specific approach relies on biosensing of FB1 through aptamers using a single CAB sequence with various reporter methods. Although new CAB discovery would open versatile sensing opportunities, methods for CAB discovery is an underexplored area in general as well as for FB1 aptamer.

In this study, we explore three analytical methods for novel CAB discovery for FB1 aptamer. A series of CAB sequences placed across the FB1 sequences were evaluated through colorimetric, fluorescence, and electrochemical methods. Among these, colorimetry relied on hemin DNAzyme-based reporter assay, while the other two exploited fluorescent or electrochemical intercalation into dsDNA structures generated as a result of CAB-aptamer complex formation. All three methods identified a common 16 nt CAB region FB1 aptamer most of the second category studies are reliant on a single CAB sequence against FB1 aptamer, reported is based on complementary sequences rapid, portable, and quantitative detection of FB1 remains a high priority unmet need.

## Acknowledgement

This work was supported by the Indo-French Centre for the Promotion of Advanced Research (CEFIPRA/IFCPAR) grant (Ref no 70T09-2), ANRF-ARG grant (ref no ANRF/ARG/2025/002756/LS), and Mahindra University internal funding to “Interdisciplinary Centre for Nanosensors and Nanomedicine”. The authors are grateful to Prof Yajulu Medury (Vice-Chancellor of Mahindra University), Prof. Rajinder S. Chauhan, and Prof. Bishnu Pal for their encouragement and constant scholarly support.

