## Supplementary Data for "Building a magnetic particle-mounted aptazyme-based FB1 electrochemical sensor through cross-methodological discovery of complementary aptamer binder (CAB) elements"

*, Corresponding author, will handle communications ([souradyutighoshacademic@gmail.com](mailto:souradyutighoshacademic@gmail.com); [souradyuti.ghosh@mahindrauniversity.edu.in](mailto:souradyuti.ghosh@mahindrauniversity.edu.in))

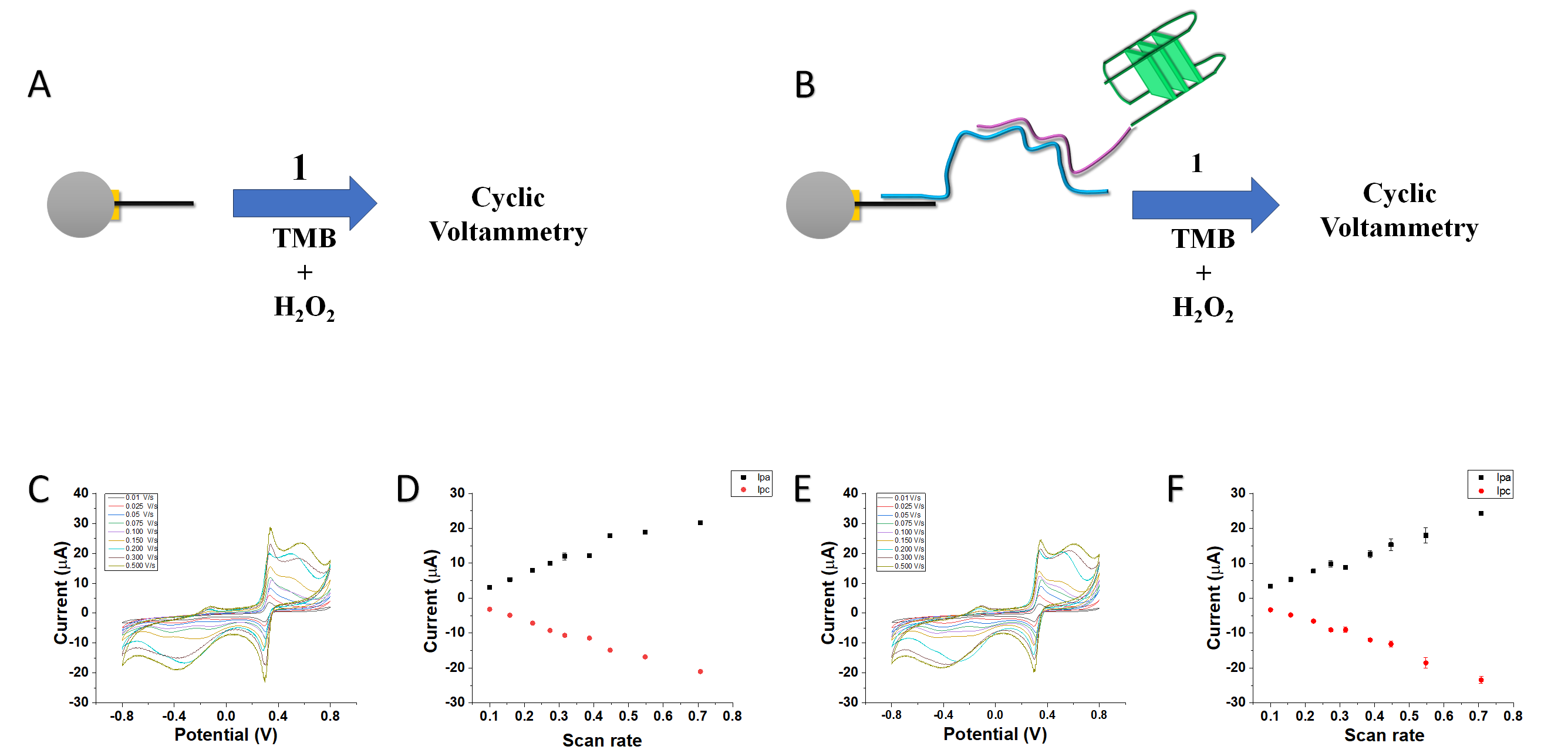

**Figure S1.** Cyclic voltametric analysis of magnetic bead alone and bead-bound aptazyme. Panel A, Schematics of magnetic bead with immobilizer sequence (aptazyme absent). Panel B, Schematics of magnetic bead with immobilizer-bound aptazyme. Panel C and D, Cyclic voltametric analysis and current vs scan rate plots for magnetic bead with immobilizer sequence (aptazyme absent), respectively. Panel E and F, Cyclic voltametric analysis and current vs scan rate plots for magnetic bead with immobilizer-bound aptazyme, respectively.
